# Limited Generalization of Visual Representations from Static to Dynamic Conditions

**DOI:** 10.64898/2026.12.10.773048

**Authors:** Sebastian Montesinos, Shruti Japee, Lina Teichmann, Chris I. Baker

## Abstract

Studies of visual perception frequently use briefly presented static images, even though natural visual input is continuous and dynamic. Our aim in the present study was to determine the extent to which representations evoked during the presentation of complex, static stimuli generalize to movies involving those same stimuli. We used human magnetoencephalography (MEG) to compare the time course of brain activity as participants viewed rapidly flashed static images and dynamic movies of oriented human heads. We trained classifiers on the responses to the static images and tested them on responses to the dynamic movies. Our results reveal that while there is some generalization from static images to dynamic movies, it is limited: generalization was much stronger for the orientation at the onset of the movie than for later orientations, and the accuracy of models trained on static stimuli faded over the course of even a three-second movie. Further, the peak signal associated with the onset of the static stimulus was less generalizable than later responses. Finally, we found evidence that representations are predictive early on in movies, but shift to being increasingly lagged relative to the current input as movies progressed. Collectively, these findings raise questions about the extent to which neural responses measured using static stimuli with sudden onsets generalize to dynamic vision.

## Introduction

A key issue in neuroscience is the extent to which neural responses measured in tightly controlled laboratory settings generalize to real-world, natural conditions. Visual neuroscience experiments frequently examine responses to briefly presented static images while participants fixate centrally, even though natural vision involves continuous, dynamic input. To make experiments more naturalistic, researchers have started examining neural signals in free-viewing paradigms where participants watch movies. Yet, the extent to which responses during movie viewing correspond to responses measured with more constrained stimulus presentation remains an open question. Here, we attempt to bridge this gap by systematically examining the extent to which neural responses to static images of oriented heads, measured with magnetoencephalography (MEG), generalize to a movie of the same head rotating.

Evidence for generalization of responses to static stimuli to dynamic contexts remains limited and depends heavily on the stimulus used. For instance, time-resolved neuroimaging studies (e.g., M/EEG) have reported that responses measured while static shapes are presented in random positions generalize to dynamic motion trials, allowing stimulus position to be decoded (Hogendoorn & Burkitt, 2018; Teichmann et al., 2022; Turner et al., 2025). On the other hand, several lines of neurophysiological evidence suggest that neural processing for complex stimuli such as faces fundamentally differs in static and dynamic contexts, such that generalization may not occur. For instance, single-unit recording studies from face-selective patches in macaques have shown minimal generalization between a continuous, dynamic movie and isolated static snippets extracted from the same movie (Russ et al., 2023). Similarly, the responses of body-selective neurons in macaque inferotemporal cortex could not be solely predicted from their selectivity to static images (Raman et al., 2023). Such results have led some researchers to suggest that the temporal structure imposed by paradigms locked to the onset of a stimulus is fundamentally ungeneralizable to the real world, in which vision continuously unfolds (Leopold & Park, 2020; Leopold, 2024). Therefore, while evidence for generalization exists for very low-level stimuli, empirical and theoretical questions remain about the extent to which generalization persists for more natural, complex stimuli.

A lack of generalization from static to dynamic images could reflect the importance of motion features to neural responses, or the impact of sudden onset/offset transients. Abrupt transients are associated with highly salient changes in low-level features and rapid changes in feedforward processing that are not present when visual input is dynamic and continuous. Consistent with this view, prior research has shown pronounced changes in the neural response to a flashed visual stimulus over time (Sugase et al., 1999; She et al., 2024). While these changes have been interpreted as changes in the neural code over time, they could also reflect the impact of abrupt stimulus onsets early in the response, followed by a sustained response that may better reflect processing during natural vision with continuous input. A recent EEG study investigated how the time course of neural processing differs across contexts by presenting participants with the abrupt onset of a scene, or a movie in which one scene morphed into another (Duymaz et al., 2026). While they found some evidence for generalization from the static scene to the morphed scene, they also found that the rapid, hierarchical profile of neural processing in the static case was fundamentally unlike the profile of processing given continuous, dynamic input.

Differences between responses to flashed versus continuously changing stimuli could also reflect the role of prediction in vision (Walsh et al., 2020). Strikingly, the EEG studies that decoded the position of a moving stimulus from responses to a briefly flashed image found that estimates of the stimulus position during perceived motion were shifted towards anticipatory representations after accounting for neural latency (Hogendoorn & Burkitt, 2018; Turner et al., 2025). The authors argued that these shifts represent increasing compensation for neural processing delays at later stages of processing. Similarly, recent work has reported that responses to movies of complex biological motion (e.g., dancing) are predictive, and that disruptions to priors about such sequences diminish the predictive nature of responses (De Vries & Wurm, 2023). Taken together, these studies suggest that continuous input may trigger predictive mechanisms that make processing fundamentally unlike what occurs in static contexts.

In sum, previous research has provided mixed evidence for generalization from flashed static to dynamic stimuli, with potential effects of both onset transients and predictive processing. The strongest evidence for generalization comes from studies of simple visual stimuli, but studies using complex, dynamic movies have reported significantly reduced generalization. The aim of the present study was to systematically investigate the extent to which representations of high-level static stimuli generalize to dynamic contexts. We presented participants with both rapidly flashed, static human heads and dynamic movies of the same head rotating in space, while simultaneously recording brain activity using MEG. Because the dynamic changes occurred in a precisely controlled circular space in which movies followed a predictable trajectory, we were able to estimate exactly when responses to static input were generalizable, and the extent to which dynamic representations contained anticipatory content. Overall, while we found evidence for generalization, we also found that this generalization declined over the course of a 3-second movie, and that models trained on the early peak signal associated with static images generalized less well than models trained on later parts of the response. Furthermore, we found that as movies progressed in time, the neural representation shifted from a slightly predictive signal that tracked ahead of the currently viewed stimulus to a response that increasingly lagged behind it.

## Results

We presented participants with static images of an oriented head and movies of a head smoothly rotating through 180 degrees. There were a total of 16 static image conditions, sampled from the 360° space as the head rotated about its vertical axis (Figure 1A). Each image was presented for 300 ms, with a 500 ms interstimulus interval. There were also 16 movie conditions with 8 possible starting positions (indicated by the asterisks in Figure 1A). During each movie, the head smoothly rotated 180° over 3 seconds (an example of a movie is provided as Supplementary Movie 1) Two attentional tasks were utilized: during static runs, participants pressed a button if they saw the same head orientation twice in a row. During dynamic runs, participants pressed a button if they saw a movie that reversed rotation direction. Trials involving these attentional checks were excluded from all analyses.

**Figure 1:**
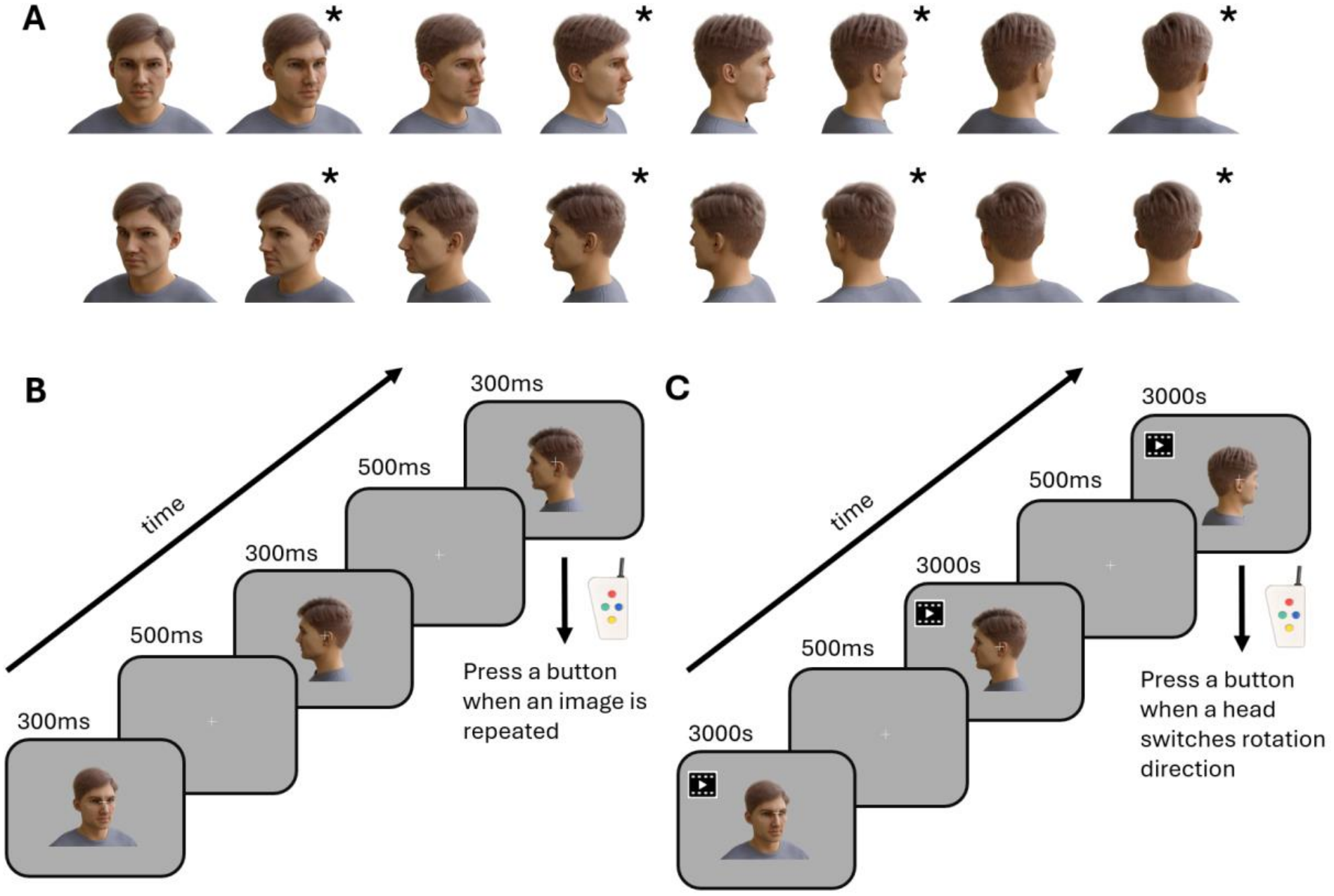
A) The 16 static orientations employed in the static trials during the experiment. Asterisks mark the starting positions for movie conditions. B) Trial sequence during static runs. Participants pressed the button whenever the same orientation was repeated. C) Trial sequence during dynamic runs. On each trial, the movie started at one of the eight head orientations marked with asterisks in 1A. The head then rotated a total of 180° in circular space over 3 seconds. To generate the movies, a new head image was displayed every 3° (not shown here), creating the appearance of smooth motion. Each movie passed through 9 of the orientations presented during static trials in total. The head could rotate in either direction, producing a total of 16 dynamic conditions (8 starting positions, 2 directions).

Our analyses had three primary aims. First, to investigate the temporal profile of neural responses to head orientation over time. Second, to assess whether the static response to head orientations generalizes to dynamic contexts, and whether this generalization systematically differs depending on training and testing times. Third, to examine any evidence for the processing of anticipatory content by examining whether responses to movies show bias towards the future content of movies, or systematically lag behind the current input.

### Two Distinct Phases of Static Oriented Head Representations

Our first aim was to characterize the representational structure of responses to head orientation over time. We used a linear discriminant analysis (LDA) classifier to perform 16-way decoding of static head orientation at every timepoint during a trial, for each participant. To cross-validate, we used a leave-one-run-out approach, in which data from one experimental run were held out as a testing set, and data from the remaining runs were used for training (data within each run were balanced across conditions). This procedure was repeated for each run, and then accuracy was averaged across all cross-validation folds.

Results indicate that decoding of head orientation in response to rapidly presented static stimuli begins to emerge around 90 ms and shows two distinct stages of processing: a highly decodable initial peak response around 120 ms, and a second, lower, and more persistent peak around 330 ms (Figure 2A). In order to characterize the peaks of these two processing stages, we estimated the local maxima in average decoding in the first 100–200 ms after onset, and after 300 ms post-onset. These two times (124 ms and 329 ms) were used to center our training windows during later cross-decoding analyses.

**Figure 2:**
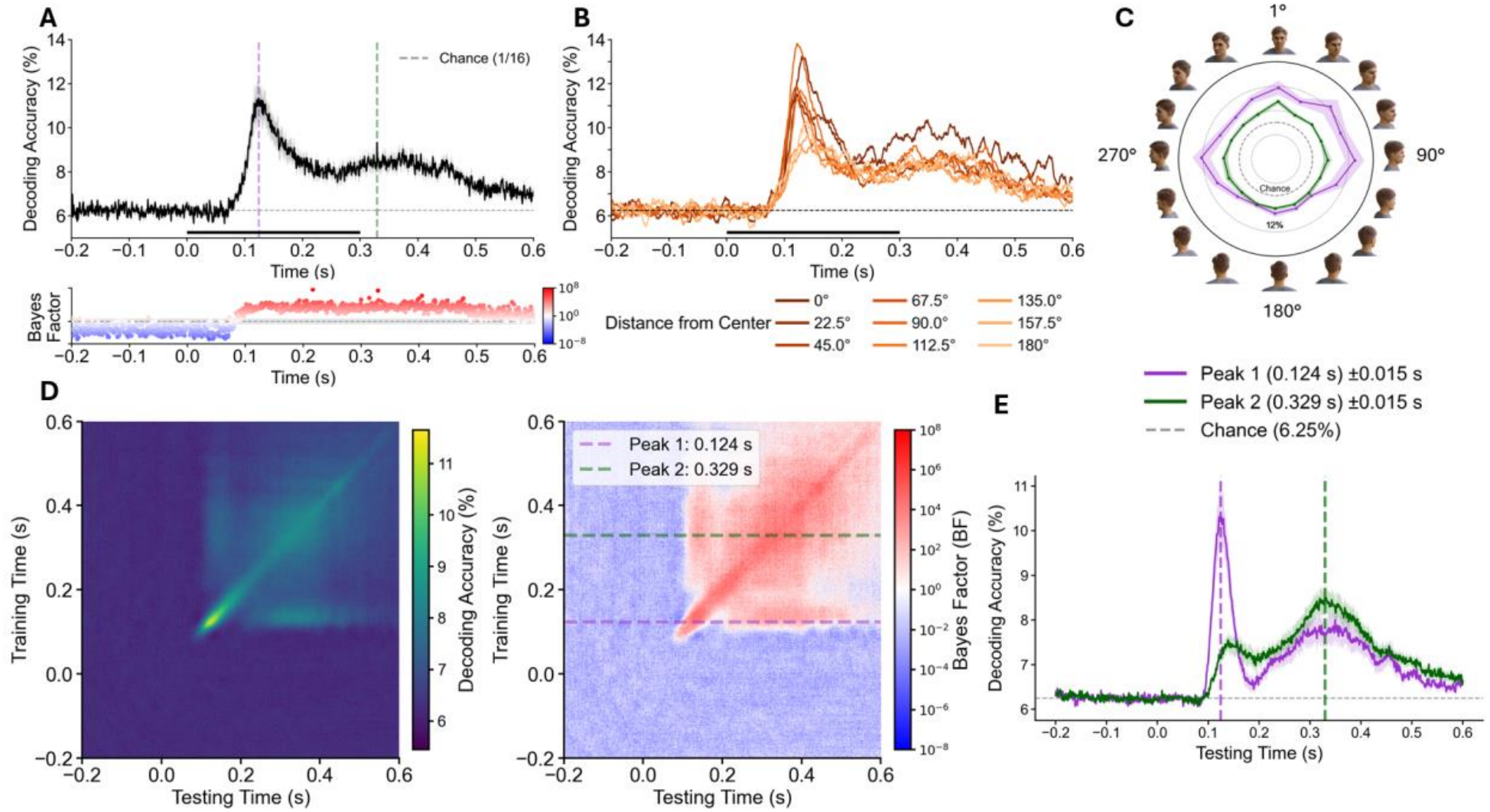
A) Decoding of head orientation within the static conditions. Dashed line indicates theoretical chance (6.25%). The shaded band around the decoding line represents the standard error of the mean across participants. Here and in subsequent figures, the purple and green lines represent the early and late peak times in decoding, respectively, used later for training models in cross-decoding analyses. The plot underneath shows the Bayes factors (BFs) across all timepoints, with the dashed line at 10^0^ representing neutral evidence, the gray band representing inconclusive evidence for either the null or the alternative (⅙ < BF < 6), and red and blue representing the strength of the evidence for the alternative and the null, respectively. B) Decoding accuracy as a function of angular distance from the center orientation (1°). The center and back orientations are plotted individually, whereas all intermediate orientations were collapsed across their symmetrical pairings (e.g., 22° and 337° were 22.5° from the center). C) Decoding accuracy for each individual head orientation at the two peak times identified for static decoding. Shading around the lines represents the standard error. D) Temporal generalization within the static trials, with models trained (vertical axis) and tested (horizontal axis) at every timepoint. The plot on the right shows the same matrix but with BFs at each training and testing point. E) Decoding within static trials extracted from models in the temporal generalization matrix at each peak training timepoint, averaged across a 30 ms window around that timepoint. The cross-decoding analyses in subsequent sections utilized this same time-window for training.

To characterize the representational profile of responses to head orientations, we investigated decoding for each of the 16 static conditions separately using the same LDA decoding approach. Using the center orientation as a reference point, we averaged the decoding accuracy over equivalent angular rotations for both rotation directions (Figure 2B). Additionally, we summarized the overall decoding across all sixteen conditions by examining the average decoding accuracy for each condition in a 30 ms window centered on the two peaks determined previously from the average decoding time courses (Figure 2C). Overall, the decoding time courses were similar for all orientations, but there was some anisotropy present across orientations, especially during the early peak with highest decodability for the center (12.2%), left (12.8%), right (13.5%), and 45-right (12.9%) orientations. For the late peak, decodability was similar for all orientations, except for the center, which showed higher accuracy. A 2 (early vs. late peak) × 16 (angles) analysis of variance revealed a main effect of angle (F_15,285_ = 3.958, Greenhouse-Geisser corrected p = 0.003), a main effect of peak (F_1,19_ = 17.171, p < 0.001), and importantly, a significant interaction (F_15,285_ = 3.697, Greenhouse-Geisser corrected p = 0.003), suggesting greater anisotropy during the early peak compared to the late peak. Additional one-way ANOVAs within each peak revealed a significant main effect of angle for the early peak (F_15,285_ = 4.225, Greenhouse-Geisser corrected p = 0.002) but not for the late peak (F_15,285_ = 1.861, Greenhouse-Geisser corrected p > 0.1), confirming the presence of anisotropy during the early peak.

Finally, to examine the overall generalizability of models trained on head orientation within static trials, we conducted a temporal generalization analysis. The same procedure was used as in the LDA classification across the 16 conditions, except that decoding was evaluated across all testing times for every training time (Figure 2D). Overall, there was clear generalization of decoding following stimulus onset. To look more closely at the generalization for the two peaks identified earlier, we examined decoding in a 30 ms window around these two times, extracted from the temporal generalization matrix (Figure 2E). There was generalization throughout the time course of responses for both peak training times, although generalization reached a local minimum around 200 ms following stimulus onset, and the window for generalization around the peaks was shorter for the early compared with the late peak.

In sum, decoding of static head orientations reveals two distinct phases of processing: 1) a sharp, initial peak involving stronger decoding, more anisotropy in the representation of head orientation, and narrower generalization over time, and 2) a later, sustained peak characterized by weaker decoding, a more isotropic representation of head orientation, and stronger generalization over time. These results demonstrate that models trained on static orientations contain rich representational content about head orientation and therefore should be suited for generalization to a dynamic context in which this information continuously changes. We turn next to that question.

### Stronger Generalization from Static to Dynamic for Later Time Periods

To assess the generalizability of representations between static and dynamic heads, we began by evaluating cross-decoding accuracy of static models across all movies. We trained models on responses to the sixteen static conditions using a 30 ms sliding window that advanced every 10 ms in static trials (Figure 3A). We applied these models to movie trials, evaluating decoding accuracy in a 30 ms window around the appearance of each of the sixteen static orientations. Accuracy was defined as the proportion of predictions that correctly identified the actual orientation that appeared at the center of that window in dynamic trials. For this analysis, we excluded the appearance of orientations at the onset of the movies, since these timepoints are nearly equivalent to the presentation of a static head (see also the next section).

**Figure 3:**
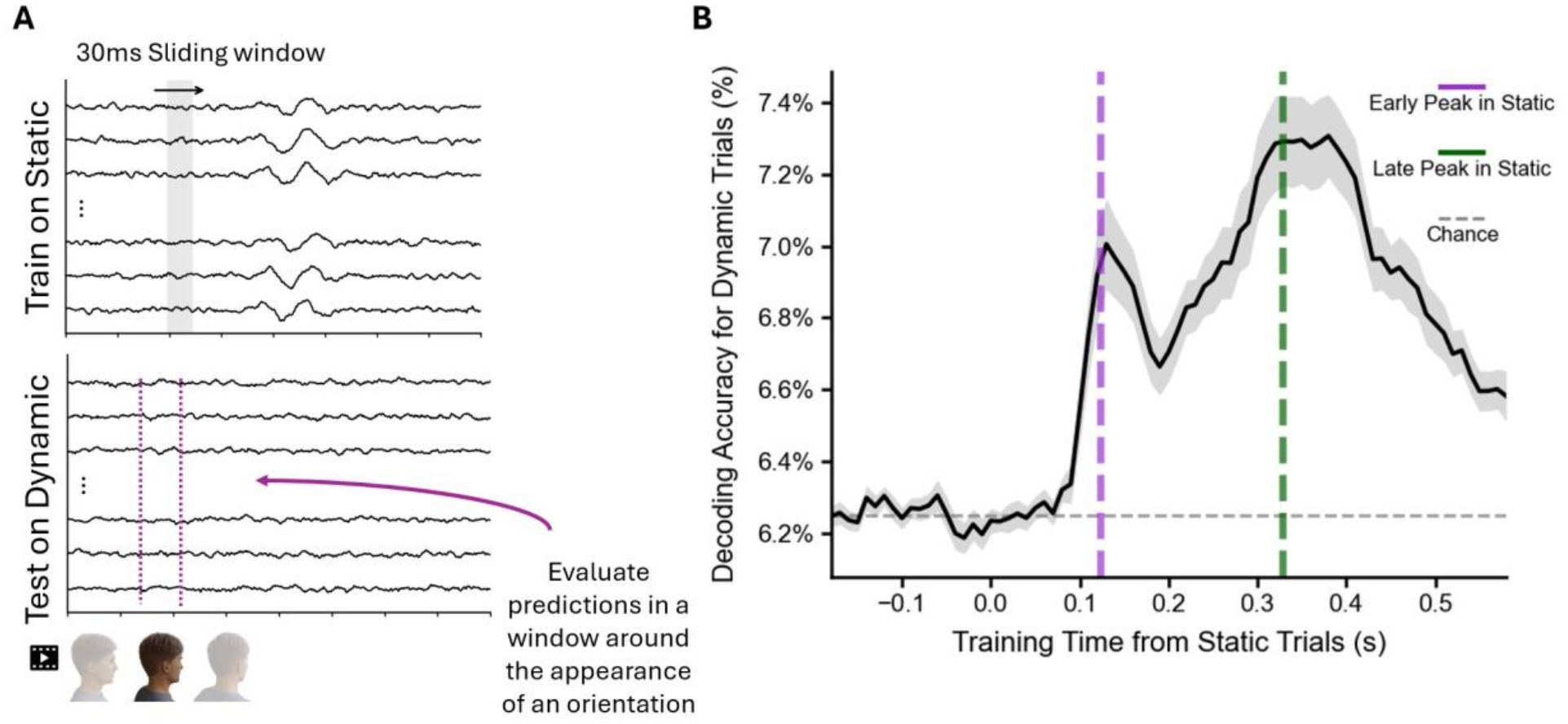
A) Schematic visualizing the approach to cross-decoding: we trained models using a sliding window of 30 ms training times that advanced in 10 ms increments across static trials. We applied these models to 30 ms time windows within movies in which one of the 16 static orientations appeared, defining accuracy as predicting that orientation. B) Cross-decoding of orientation across dynamic trials, with training time in static trials on the x-axis (representing a sliding window), and accuracy for predicting orientations in dynamic trials on the y-axis. In this plot, accuracy was averaged across all orientations in all movies, excluding the orientation at movie onset, which would have been approximately equivalent to static-static decoding.

The results show that head orientation during a movie can be decoded using the responses generated during brief, static presentations (Figure 3B), although accuracy is much weaker than we observed for static-static decoding. To assess differences in cross-decoding over time, we performed a paired t-test comparing the average decoding for the early and late peak times identified in static decoding, using the three sliding windows that contained each peak. Results indicated that decoding was significantly higher at the later peak time, t(19) = 4.165, p < .001. Therefore, unlike in the static case where earlier models were most accurate, models trained on the later timepoints in static trials generalized more strongly to the movie trials than models trained on earlier timepoints. This suggests that although within-static decoding was much stronger for the early peak, this did not translate to stronger cross-decoding for dynamic trials containing the same content.

### Fading Generalization of Static Representations to Dynamic Movies

While the initial analysis above provides a global estimate of how well the static representations generalize, generalizability could vary over the course of a movie. For instance, orientations that appear earlier could be decoded more strongly than later orientations because of increased novelty. Alternatively, orientations that appear later could be decoded more strongly because preceding stimulus information supports the processing of future orientations. To investigate these possibilities, we conducted a second analysis that maintained ordinal information about the sequence of head orientations. We trained two models on 30 ms windows centered on the two peaks previously identified in the static trials. We used these models to decode the appearance of the sixteen orientations in movie trials, but we did not collapse across all orientations. Instead, since movies differed in their starting position and therefore the sequence of head orientations displayed, we coded each orientation’s appearance in a trial by its *ordinal position* within that movie. For instance, in a movie starting at 157° and rotating left, the ‘2nd’ static orientation to appear would be 180°, whereas if the same movie rotated right, the ‘2nd’ orientation to appear would be 135°. We then examined decoding for each ordinal position, averaging across all movies, and aligning the decoding time courses to the onset of each orientation (Figure 4A).

**Figure 4:**
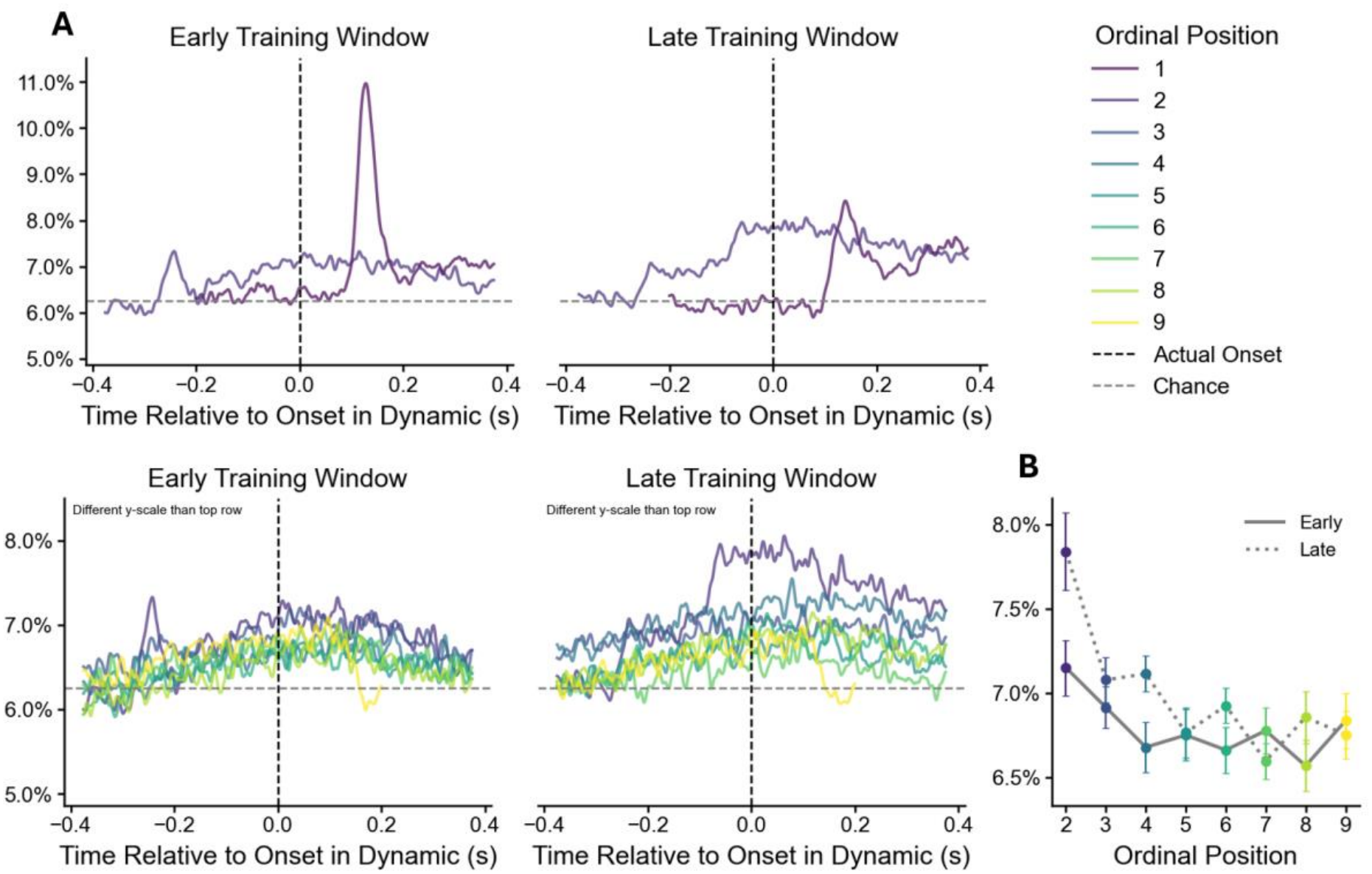
A) Decoding accuracy for predicting orientations in dynamic trials by ordinal position (the relative order in which orientations appeared in a movie) averaged across all movies. The appearance of orientations in movies was aligned across time, such that the vertical line at 0 s represents the actual onset of each ordinal position. For instance, the line for ‘2’ represents how often a model trained on static trials predicted the *second* orientation to appear in movies, and 0 s represents the actual onset of that second orientation. The top two plots compare only the first and second ordinal positions, since decoding of the first ordinal position was essentially static-static decoding, whereas the bottom two plots compare decoding across all other ordinal positions. The two plots on the left show the performance of models trained on the early peak in static trials, whereas the two plots on the right show performance for models trained on the late peak in static trials. B) Average decoding accuracy for ordinal positions 2-9 in a 30 ms window around the appearance of each ordinal position. The two lines show results for the early and late peak training times, demonstrating reduced decoding accuracy on average as ordinal position increases.

Given that the onset of the first orientation in a movie is similar to the onset of a static stimulus, we began by focusing on the first two ordinal orientations (Figure 4A, top row). As anticipated, for the first ordinal orientation, decoding was very similar to within-static decoding, with stronger decoding for the early than late training window (see Supplementary Fig. 1 for further comparison). For the second ordinal position, however, decoding was overall substantially weaker, demonstrating greater generalization when there is a sudden onset compared with a gradual evolution of a specific head orientation. Further, decoding was stronger for the late compared to the early training window. Finally, while the peak of decoding for the first ordinal position was around 124 ms, the peak for the second ordinal position was closer to the onset time of that orientation in the movie, suggesting the presence of predictive information. Next, we compared the second through ninth ordinal orientations (Figure 4A, bottom row). Decoding was strongest for the second ordinal orientation and appeared to decline over the course of the movies. We performed a 2 (early vs. late peak) × 8 (ordinal positions 2 through 9) analysis of variance of the decoding accuracy data, which revealed a main effect of peak (late > early; F_1,19_ = 7.181, p = 0.015), a main effect of ordinal position (F_7,133_ = 7.531, Greenhouse-Geisser corrected p < 0.001), and a significant interaction (F_7,133_ = 4.318, Greenhouse-Geisser corrected p = 0.007). The main effect of peak suggests that the early peak response to static images is much less generalizable to the dynamic settings than the later sustained response: across positions, decoding was strongest when trained on the late peak. The main effect of ordinal position suggests that decoding accuracy significantly dropped for later ordinal positions relative to earlier ordinal positions, and the interaction suggests that the decline in decoding accuracy was stronger for models trained on the later peak. This effect can be visualized most easily in Figure 4B, which shows the average decoding by ordinal position in a 30 ms window around the onset of that position in movies. Therefore, although static representations are generalizable to dynamic contexts, this generalizability declines over time, even within a 3-second movie.

In sum, decoding models trained on static conditions and tested on dynamic conditions suggest that generalization is stronger for late compared with early training times, and that generalization diminishes over the course of the movie.

### Representations Increasingly Lag During Movie Watching

Thus far, we have used decoding models trained and tested on specific orientations to investigate generalization from static to dynamic conditions. However, orientation is a continuous feature in the movies, and participants may have predictive representations that anticipate upcoming orientations, or lagged representations that reflect recently presented orientations. To investigate this, we used regression-based decoding to produce a precise estimate of head orientation at any given timepoint in movies, allowing us to compare head orientation estimates based on models trained on static trials to the actual orientation at any timepoint in a movie. This enabled us to assess not only generalizability from static to dynamic trials, but also the relative lag or anticipatory nature of neural representations during dynamic trials.

To perform this analysis, we trained ridge regression models on MEG activity during static trials using the 30 ms early and late peak windows identified earlier. Because the head orientations were in a 360° space, we transformed the orientations passed to the model to sine and cosine components before fitting the model. We then applied these trained models to every timepoint in the movie, and transformed the sine and cosine values back to continuous angular estimates in degrees. Finally, we computed relative error by comparing the actual orientation in each movie at each timepoint to our model estimates. We used a positive sign to indicate that the error was anticipatory, meaning the model estimate was shifted in the direction of orientations that would occur later in that movie, and a negative sign to indicate lag, in that the model estimated a representation shifted towards what had already occurred in that movie.

In Figures 5A and 5B, the black dotted vertical line at 0° represents the *actual orientation that appeared in a movie at that timepoint*. The red-dotted vertical line at -7.45° represents how much we would expect a representation to lag given delays due to visual processing latency. This value was calculated by multiplying latency to the first peak in decoding for the static model (124.16 ms) by the stimulus rotation rate (3° every 50 ms). In other words, if a model perfectly tracks the orientation in the movie, we would expect it to tightly align with the red dotted line. Deviations from this line represent lag or prediction.

**Figure 5:**
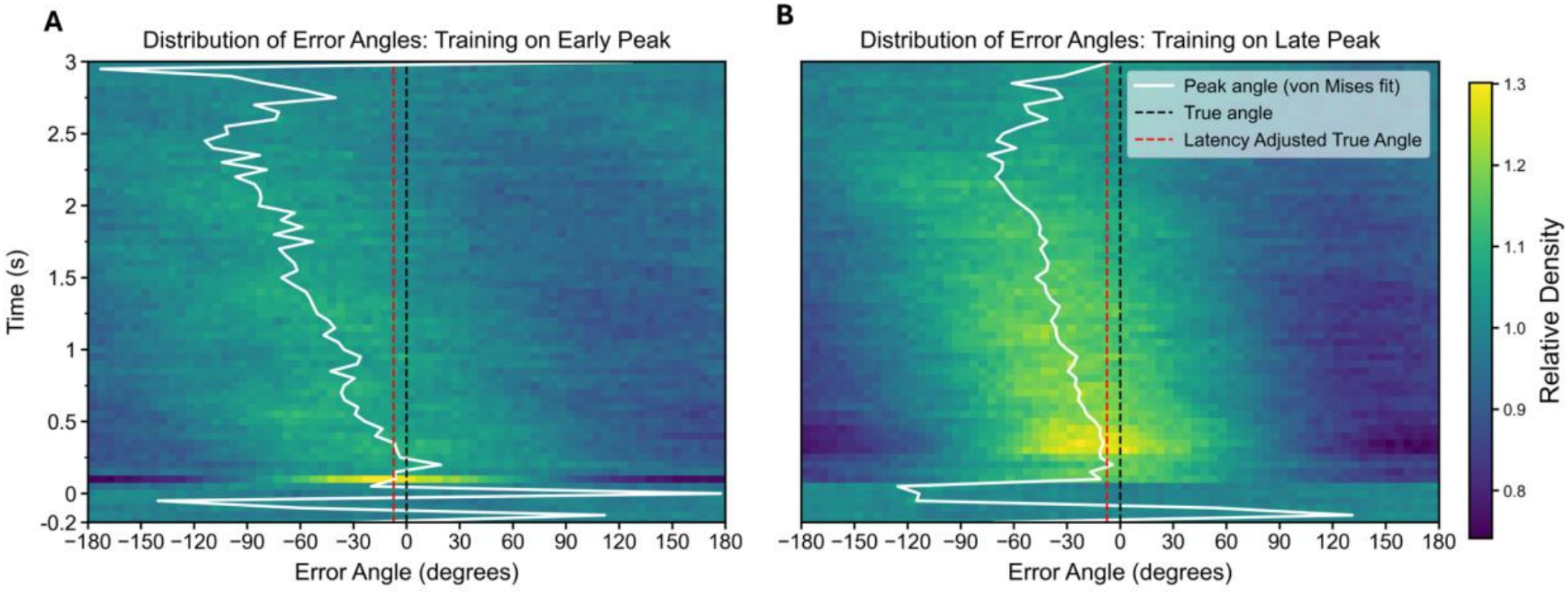
A) Distribution of errors for regression models trained on the static trials at the early peak decoding window and applied to dynamic trials. The y-axis represents time in movies, with onset at 0, and the x-axis represents error relative to the actual head orientation in a given movie at that timepoint: negative error indicates lag (the model predicts what occurred previously), whereas positive error indicates prediction (the model predicts what will happen next). To summarize these distributions, we fit von Mises curves at every timepoint to determine the peak represented angle, plotted over time in white. The vertical black line represents the actual position of the movie, and the red line represents our estimate for what a model that perfectly tracks the movie would predict given neural processing latency. The color bar measures the density of predictions in each bin, relative to what would be expected if the distribution was uniform (1 represents uniform density). Before the movie onset at 0 s, the ‘correct’ angle was considered to be the angle corresponding to the first head-orientation for that movie. B) Distribution of errors for regression models trained on the late decoding window and applied to dynamic trials.

Our results reveal two interesting patterns. First, consistent with our previous analyses, generalization for the model trained on the early peak was strongest at the beginning of movies, showing a tight distribution of more accurate orientation estimates at the band around 120 ms (Figure 5A). On the other hand, the late model showed a broader distribution of accurate predictions for a longer period after onset, and less generalization early on. Both models also became less concentrated, approaching a more uniform distribution, by the end of the 3-second movie.

Second, we assessed predictive vs. lagged content in the neural signal. We found that the representation of orientation in movies did not uniformly track the actual input, predict future input, or lag behind the current input. Instead, the pattern changed as time progressed: early on, the representation of orientation was either slightly predictive (Figure 5A) or closely tracked the actual orientation of the movie at that timepoint (Figure 5B). However, as the movie progressed, the representation of head orientation increasingly lagged behind the real input, and the fall-off appeared slightly sharper for models trained on the early peak window than for those trained on the late peak window.

In sum, our results lend support to neither a strict predictive model nor a non-predictive account of neural processing: instead, the extent to which representations lag behind the current input systematically changed over time as a continuous stimulus was presented. Although neural signals were more predictive following stimulus onset, their representational content shifted towards increasingly lagged representations as time progressed.

### Decoding performance not explained by eye movements

An important consideration for our results is the potential contribution of eye movements. Although participants were asked to fixate during the presentation of both static images and movies, we observed that some participants made small eye movements towards the end of the static and movie trials. Although independent component analysis (ICA) was used during preprocessing to remove eye-movement-related signals, we also repeated two of our primary analyses separately using frontal and occipital sensors to rule out any residual contribution of eye movements to the pattern of results we observed. Any contribution of eye movements would be expected to be stronger in frontal compared with occipital sensors (Quax et al., 2019). For the occipital sensors, we observed a pattern of results for static decoding and cross-decoding that was very similar to that observed with a whole-head analysis, although the absolute level of decoding was slightly higher (Figure 6). In contrast, for the frontal sensors, we found far weaker decoding accuracy. In sum, while we cannot rule out any effect of eye movements as there was a very slight increase in decoding accuracy in the frontal sensors over time, the bulk of the effect is clearly in the occipital sensors. Therefore, differential eye movements are unlikely to account for the overall pattern of results that we observed.

**Figure 6:**
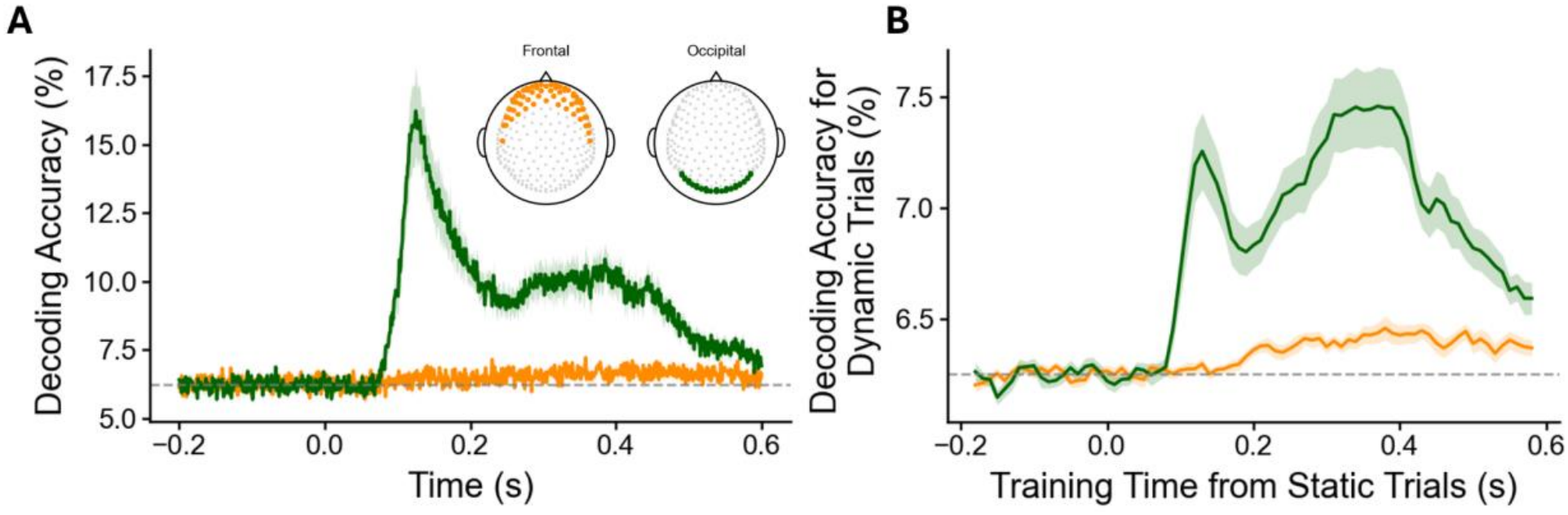
A) Decoding within static trials using only the frontal and occipital sensors. The same LDA classification was used as in Figure 2A. B) Cross-decoding from the static to dynamic trials using the sliding window described in the previous section (see Figure 3), performed separately for frontal and occipital sensors.

## Discussion

We have shown that representations of briefly flashed visual stimuli of oriented heads do generalize to dynamic contexts in which those same stimuli change continuously over time. However, this generalization is limited. First, decoding accuracy was much higher for static-static decoding than static-dynamic decoding. Relative to chance, decoding accuracy was nearly 5 times stronger for the orientation at the onset of the movie (similar to a static onset) than for even the second ordinal orientation. Second, generalization from static to dynamic was stronger when training on the later (∼330 ms) compared with the early (∼120 ms) part of the static response, suggesting that the early part of the response may contain information specific to the transient signal elicited at stimulus onset. Third, generalization from static to dynamic contexts declined over the course of the 3-second movies, especially for the early part of the static response, raising questions about how persistent generalization may be across longer time scales. Finally, after compensating for neural processing latency, we found that early responses to dynamic input may be slightly predictive of upcoming information, but that the signal associated with previously seen inputs quickly dominates and leads to increasing lag. Collectively, these results highlight important differences in the response to briefly flashed versus continuous stimuli that have consequences for understanding natural, dynamic vision.

Our results may help to reconcile seemingly disparate findings in the literature. Our finding of generalization between static and dynamic presentations is consistent with prior work on the movement of simple shapes (Teichmann et al., 2022; Turner et al., 2025). At the same time, our demonstration that static-to-dynamic generalization is weaker than static-static decoding or decoding at movie onset is also consistent with prior work showing limited generalization in the context of complex movies (Russ et al., 2023). One possible explanation for these apparently disparate findings is that the degree of generalization may reflect both the complexity of the visual input and the overall spatiotemporal context of the movies. While our rotating head stimuli are more complex than simple shapes (cf. Teichmann et al., 2022; Turner et al., 2025), the overall complexity and context are considerably simpler than natural movies (cf. Russ et al., 2023). Further, our movies were relatively short (3 seconds), yet even within this time frame, we observed fading generalization, which may explain the weaker effects reported in the literature for longer movies (Russ et al., 2023). Together, our work and prior results suggest that generalization between static and dynamic stimuli exists in some contexts, but may become increasingly limited as the visual and temporal complexity of the stimuli increases.

The finding of limited generalization from static to dynamic conditions has important implications for relating results in highly controlled experimental settings to naturalistic vision. One approach is to use more naturalistic approaches, such as free-viewing paradigms in which participants watch long movies without an explicit task (Whittingstall et al., 2010), or to use emerging technologies, such as OPM-MEG, which could allow neural recordings during natural, unrestricted movement (Brookes et al., 2022). Although these methods promise exciting advances, they also involve highly unconstrained settings that make comparisons with classic findings in visual neuroscience difficult, especially when basic questions about generalizability between these settings remain unanswered. The present study offers an intermediate path between these two approaches: to understand the influence of naturalistic contexts on neural systems, we must examine whether and how visual processing in the static settings traditionally used in neuroscience experiments generalizes to other contexts (Nau et al., 2024).

Our results also contribute to our understanding of predictive coding, as we found some evidence for prediction in the neural signal early in movies, but increasing lag as movies progressed. Previous studies that have examined prediction using time-sensitive methods such as EEG and MEG have sometimes focused on the *representational content* of a predictive signal as opposed to how representations change over the course of longer, dynamic inputs. For instance, one MEG study used representational similarity analysis to compare computational models describing responses to videos of a ballet dancer at different levels of abstraction, and found that neural activity for abstract features was most predictive (De Vries & Wurm, 2023). Other studies have found that predictable motion facilitates predictive representations for position information, but they do not find evidence that the lag systematically changes over the course of a movie (Hogendoorn & Burkitt, 2018; Turner et al., 2025). Because we used relatively longer movies, we were able to examine how the relative contribution of prediction changes as a movie progresses. We find evidence that the extent of lag and prediction varies as a function of temporal context, which suggests that future research should preserve and examine the contribution of this context.

One potential explanation for the increasing representational lag involves task demands and attention. When stimuli first appear, participants may engage in a more active form of perception in which they anticipate what could happen next. This process may be bolstered by greater uncertainty about movement direction at the beginning of a movie. As a movie progresses, uncertainty about direction resolves, and participants become more passive and less anticipatory, leading to representational lag. However, this explanation is not fully satisfying, because it does not explain why we find representational lag while other studies do not (cf. Hogendoorn & Burkitt, 2018; Turner et al., 2025). Another potential explanation for our results comes from research on temporal receptive fields, which has found that regions higher in the cortical hierarchy integrate information across longer temporal windows (Lerner et al., 2011; Honey et al., 2012). Perhaps representational lag increases during continuous input because as time continues, higher order regions are integrating information over the whole duration of previous input from the movie. This could explain why increasing lag was only observed in our study, which used relatively longer movies and preserved their temporal information.

There are a number of important limitations worth noting for the interpretation of our data. First, we used only one kind of stimulus, i.e., the head of a single 3D avatar as it rotated, and we trained our models using these varying head orientations. Thus, our results may not be fully representative, since different properties of complex stimuli may vary in their predictability, and certain properties may generalize better from static to dynamic contexts than others. To assess the generalizability of our results, future research should examine whether a broader range of stimuli generalize from static to dynamic contexts. Second, our study did not analyze systematic *violations* of expectation as the movies played, which would be a more direct test of predictive coding models. While the present study did include trials in which movies briefly reversed, they were used as an attention check and so could not be deconfounded from the task. Predictions are likely encoded alongside incoming input, and as a head rotates, the signal associated with the content that was just seen will presumably be encoded very strongly relative to upcoming information that has not yet hit the retina; these circumstances could lead to predictive signals being obscured by strong representations of recently presented input. Therefore, our results may underestimate prediction, even if they provide insight into how prediction and lag change over time. Future research could therefore explicitly manipulate the predictability of complex, dynamically changing stimuli while keeping previous visual content constant. For instance, one could introduce explicit stimulus conditions in which a movie plays normally up until a certain point, after which it has a probability of changing in one of two different ways across conditions. In this scenario, movies that conform with a participant’s expectations may show stronger predictive signals compared to movies with an unexpected component, which may show greater lag. Such a result would provide support for predictive coding. Third, although the present pattern of results held when we restricted analyses to sensors unlikely to contain eye movement artifacts, we did see some small, systematic changes in eye movements across participants while they watched the movie stimuli. Future research could further explore the impact of eye movements on neural representations when the sensory input is on for longer periods, as is the case in real dynamic settings.

In sum, the present study examined whether neural signals evoked by static visual content generalize to dynamic movies using MEG and a precisely controlled stimulus space. We found robust generalization early in movies, but this generalization progressively declined over just 3 seconds. This result may help reconcile findings of generalization for simple stimuli over short periods with reports of weaker generalization for more complex stimuli over longer periods. We also examined predictive signals as the movies unfolded and found that early signals were predictive after accounting for latency, but increasingly lagged behind the stimulus as time went on. This suggests that studies examining predictive coding should investigate how the relative contribution of prediction changes as the continuous input in the world unfolds.

## Methods

### Participants

Twenty participants (11 females; mean age: 29.7; age range: 21-64) were recruited for this study from the Washington, DC metropolitan area. All participants had normal or corrected-to-normal vision, and were evaluated as healthy by a health care professional. All participants gave verbal and written consent to participate according to protocols approved by the Institutional Review Board (protocol 93M-0170, NCT00001360).

### Stimuli

360 images of a three-dimensional view of a human head facing different directions in 1° increments were generated using the Human Generator Ultimate package within the software package Blender (version 4.4.3). These images were produced by evenly rotating the head about its vertical axis. Of the 360 images, 16 evenly spaced orientations were selected to present as static stimuli, including the front, back, left and right views, and 12 intermediate positions between them (see Figure 1).^1^ Stimuli are available online in the GitHub repository (see the data and code availability section). Viewing distance from the MEG screen was 80 cm, and stimuli subtended 15 degrees of visual angle for both height and width.

Movie stimuli were generated from the same set of rendered images by concatenating 60 images in increments of 3°, with each image appearing for 50 ms, creating the appearance of a smoothly rotating head. Each 3-second movie began at one of eight starting positions (22°, 67°, 112°, 157°, 202°, 247°, 292°, and 337°) and rotated through 180° in either direction, resulting in a total of 16 movie stimuli. The movies were assembled in the dynamic presentation script itself, which is also available online (see the data and code availability section).

### Task

Participants were told that they would be participating in an experiment on visual perception. They were given instructions for two types of experimental runs: static runs, in which they would view images of a head at different orientations flashed on a screen for 300 ms per trial, and dynamic runs, in which they would see the head rotate from one position to another for 3 seconds per trial. During the static trials, participants were instructed to press a button on the button box (Current Designs, Philadelphia, USA) when they saw the same head orientation appear twice in a row. During dynamic trials, participants were told to press a button if they saw a head begin to rotate in the opposite direction from its normal course towards the end of a trial. Both of these types of catch trials were excluded from data analysis. Each static run contained a total of 264 trials (15 trials for each of 16 static conditions and 24 catch trials), while each dynamic run contained a total of 122 trials (7 trials for each of 16 movie conditions and 10 catch trials). Each participant completed 4 static runs and 4 dynamic runs that were interleaved and counterbalanced across participants.

Participants were also instructed to keep their heads as still as possible during and between runs, and to fixate on a semi-transparent cross located close to the middle of the image at all times. When the head faced forward, this cross was slightly below the glabella.

### MEG Acquisition

Participants were seated upright in an electromagnetically shielded MEG chamber. Stimuli were presented using a projector outside the chamber, with images directed through mirrors onto a screen in front of the participant. MEG data were recorded at a sampling rate of 1200 Hz, using a CTF 275 MEG system (CTF Systems, Inc., Canada) composed of a whole-head array of 275 radial 1st order gradiometer/SQUID channels housed in a magnetically shielded room (Vacuumschmelze, Germany). Synthetic 3rd gradient balancing was used to remove background noise. No other online filtering was applied. Recordings were available from 269 channels because 6 sensors (MLF25, MLF66, MRF43, MLC53, MLC25, MRO13) were damaged in our system.

### Eyetracking

Eye-tracking data were collected using an EyeLink 1000 Plus system (SR Research, Ottawa, Canada) and the x-position, y-position, and pupil size in pixels were recorded on three auxiliary channels of the CTF 275 system. Eye movements were primarily recorded from the left eye at a sampling rate of 1000 Hz.

### MEG Preprocessing

The data were preprocessed using the MNE-Python software package. Raw MEG recordings were first converted into the Brain Imaging Data Structure (BIDS) format (Gorgolewski et al., 2016; Niso et al., 2018), and stimulus events were marked using the timing obtained from a photodiode signal recorded on an auxiliary channel. The BIDS-formatted data are available online (see the data availability section).

We performed minimal preprocessing on the MEG data, following recommendations in previous reviews (Grootswagers et al., 2017). The data were notch filtered at 60 Hz, 120 Hz, 180 Hz, and 240 Hz to remove powerline noise, and high-pass filtered at 0.5 Hz to remove signal drift. No low-pass filter or downsampling was applied. Finally, ICA was performed to identify artifacts associated with eye movements such as blinks, as well as muscle activity. Artifactual components were identified and removed before further analysis.

To epoch the static trials, MEG data were segmented from -200 ms to 600 ms relative to stimulus onset, and were baseline-corrected using the prestimulus interval (-200 ms to 0 ms). Similarly, dynamic trials were baseline-corrected using a prestimulus interval of -200 ms to 0 ms, and segmented to produce epochs from -200 ms to 3200 ms relative to stimulus onset.

For the regression analysis described in the next section, ‘mini-epochs’ were also separately produced from the dynamic trials: these were 60-sample chunks (50 ms) that were aligned to every distinct presentation of an orientation in the movies. As the head turned, the appearance of motion was simulated by presenting successive orientations separated by 3° every 50 ms. Therefore, each mini-epoch corresponded to the full 50 ms period that a single image appeared within a movie. These mini-epochs were extracted from the previously baseline-corrected dynamic epochs.

### Multivariate MEG Decoding

First, we investigated the decodability of head orientations over time within the static trials (Figure 2). 16-way decoding was performed using linear discriminant analysis (LDA) with eigenvalue decomposition and regularization. The model was trained and tested on each timepoint separately using a leave-one-run-out cross-validation approach across each of the four runs within the 16 static stimulus conditions. Each test run and each training set had the same number of trials in every condition. This classification was applied to each participant separately, and then decoding accuracy was averaged across all participants. Next, we examined decoding performance for each individual head orientation condition separately. We used the same LDA with cross-validation, but the model’s accuracy was computed separately for each orientation at each timepoint. This allowed us to assess how decodable each orientation was over time. Finally, we performed a temporal generalization analysis by training a classifier at each of the 961 timepoints (-200 ms to 600 ms), and testing across all timepoints, again using the same analysis approach as outlined above.

Second, we investigated cross-decoding of head orientation by training on static trials and testing on dynamic trials (Figure 3). In this analysis, all static trials (excluding catch trials) were passed to the models for training, and testing was done on data from the dynamic movie trials. First, we used a sliding window of training times that advanced every 10 ms, fitting a separate model on a 30 ms average of data at that step. These models were applied to predict the orientation in every 30 ms window around which one of the 16 orientations used in the static trials appeared in movies. We skipped orientations that appeared before sample 400 (133 ms after movie onset), as these closely corresponded to static-static decoding (see supplementary materials). Accuracy was defined as the proportion of times those predictions corresponded to the actual orientation presented at the center of that window.

Next, to assess how decodability of the various orientations changed over time, we trained two models on all static trials: one on data averaged within a 30 ms window centered on the early peak, and the other on data averaged within a corresponding window centered on the late peak (Figure 4). We applied these models to every point in the movie trials, but instead of averaging their performance across time, we preserved information about time and coded orientations by ordinal position; that is, the relative order in which orientations appeared in the movies. This allowed us to assess how strongly the decoders predicted orientations as a function of their ordinal position.

Finally, we investigated generalization using regression-based decoding to produce a precise estimate of orientation at every timepoint in the dynamic trials (Figure 5). Ridge regression is an established method for fitting models to predict continuous outcomes over time using MEG sensor responses (Teichmann et al., 2026). Static trials were used for training, with orientation encoded as its sine and cosine components in a 360° circular space. Two ridge regression models (regularization parameter α = 1000) were trained to predict these sine and cosine components from the MEG signal, with one model for each component. Training data were averaged within the same early and late windows used in the ordinal cross-decoding analyses. Finally, these trained models were separately applied to each time sample in the mini-epochs to obtain predicted sine and cosine values for that mini-epoch, which were converted back to predicted orientations in degrees (see the previous section for a description of mini-epochs).

This analysis produced a set of predictions for each mini-epoch, corresponding to a 60-sample period in which a particular orientation appeared. These predictions could then be compared to the actual orientation for that mini-epoch, producing an error measurement from −180° to 180°. The sign assigned to the error (positive or negative) was adjusted depending on the direction of rotation of the head in the movie, such that positive errors indicated representations ahead of the movie’s current orientation and in the direction of future motion, whereas negative errors indicated representations lagging behind the movie’s current orientation. For the purposes of this analysis, the ‘true’ orientation for the mini-epochs during the baseline period (before stimulus onset) was set to whatever the actual starting orientation was for the movie. We then aligned the mini-epochs across time such that we could visualize errors relative to the current orientation, as the movies progressed in time. The relative density plotted in Figure 5 was computed by dividing the observed frequency of error angles by the expected frequency given a uniform distribution for each 5° bin. Thus, numbers greater than 1 represent a greater concentration of errors around an angle than would be expected by chance.

No averaging was performed across participants during the above process: the set of predictions within each mini-epoch and across participants was preserved, such that Figure 5 shows the distribution across all errors for all participants across all movies at each timepoint. A von Mises curve was fitted to these combined distributions to estimate the overall peak error angle.

### Statistical Analyses

To assess whether classification was above chance in the within-static LDA decoding analysis, a one-sample Bayesian t-test was performed using the BayesFactor package in R (Version 4.4.3) to directly determine the evidence for the alternative hypothesis (i.e., above chance decoding) relative to the null hypothesis (chance decoding). We specified a directional alternative hypothesis restricted to standardized effect sizes greater than 0.5, using a Cauchy prior, and with values above 6 interpreted as moderate evidence for above-chance decoding (Figure 2A). A similar BF analysis was applied to the temporal generalization data, to produce a matrix of BFs representing when models across training times produced evidence in support of the alternative hypothesis (Figure 2D).

In order to estimate the latency of the peaks in decoding accuracy, we identified two local maxima: one occurring within the first 100-200 ms and another occurring after 300 ms. These peak latency estimates were used subsequently to define training windows in the cross-decoding analyses.

To assess differences in decoding accuracy across angles, i.e., anisotropy, and differences between the early and late peaks, we entered data from all participants into a two-way (2 peaks × 16 angles) repeated-measures ANOVA followed by individual one-way (16 angles) repeated-measures ANOVAs for each peak (with Greenhouse-Geisser correction for sphericity where applicable).

Similarly, to assess differences in decoding accuracy across ordinal position and between the early and late peaks, we entered data from all participants into a two-way (2 peaks × 8 ordinal positions) repeated-measures ANOVA followed by individual one-way (8 positions) repeated-measures ANOVAs for each peak (with Greenhouse-Geisser correction for sphericity where applicable).

In order to evaluate the performance of the cross-decoding approach outlined in Fig. 3, we computed the average of the decoding accuracy for each participant within a 30 ms window around the early and late peaks (∼124 ms and ∼329 ms, respectively) and used a paired t-test to compare performance of models trained on the static trials and tested on the corresponding orientations in the dynamic trials.

## Data and Code Availability

The BIDS-formatted, anonymized raw data are available on OpenNeuro here. The code for the analyses is available on GitHub [here](https://anonymous.4open.science/r/OrientationDecoding-C378/README.md). The static frames used for producing the static and dynamic movie conditions are also available in that same repository, along with the PsychoPy scripts used to present stimuli to participants.

## Acknowledgments

We thank Hector Sanchez Melendez, Nellie Simmonds, Lilly Kelemen, and Cassandra Levesque for assistance in collecting data. We thank the NIH Data Science and Sharing Team, particularly Ashley Ptinis and Eric Earl, for assistance with preparing the data for publication on OpenNeuro in BIDS format. We thank Jeff Stout for assistance with the BIDS conversion and anonymization process, including providing scripts for this process and defacing the associated MRI data, and for additional support and advice on the project. We thank Joseph Salvo for assistance with analysis of eye-tracking data. We thank Grace Edwards for comments on an earlier version of this manuscript. Finally, we thank the NIMH MEG Core, including Allison Nugent, Tom Holroyd, Anna Namyst, and Amaia Benitez-Andonegui, for advice and assistance during MEG data collection sessions.

Sebastian Montesinos is supported by the National Science Foundation Graduate Research Fellowship Program under Grant No. DGE-2444107. This research was supported in part by the Intramural Research Program of the National Institutes of Health (NIH) (ZIA-MH 002909) under an NIH clinical protocol (93M-0170, NCT00001360). This work utilized the computational resources of the NIH HPC Biowulf cluster (https://hpc.nih.gov). The contributions of the NIH authors are considered works of the United States Government. The findings and conclusions presented in this paper are those of the authors and do not necessarily reflect the views of the NIH, the U.S. Department of Health and Human Services, or the National Science Foundation.

## Author Contributions

Sebastian Montesinos: Conceptualization, Software, Data Collection, Formal Analysis, Writing—Original Draft, Visualization. Shruti Japee: Conceptualization, Software, Formal Analysis, Writing—Review & Editing, Validation, Supervision. Lina Teichmann: Conceptualization, Software, Validation, Writing—Review & Editing. Chris I. Baker: Conceptualization, Writing—Review & Editing, Supervision.

## Footnotes

1 The exact angles sampled were at 1°, 22°, 45°, 67°, 90°, 112°, 135°, 157°, 180°, 202°, 225°, 247°, 270°, 292°, 315°, and 337°.

