## Supplemental Material for "Limited Generalization of Visual Representations from Static to Dynamic Conditions"

### Supplemental Materials

#### Cross-Decoding to the First Orientation Resembles Static-Static Decoding

The first head orientation to appear in the movies, which occurred right at the onset of a movie, was *also* a head orientation presented in static conditions. Therefore, we investigated whether decoding within static conditions was similar to cross-decoding from static trials to the *first* orientation to appear in movie trials (Supplementary Figure 1). First, we trained an LDA model using the *same average window* that was used for training in cross-decoding and tested it across all time points in static trials (within-still in Supplementary Figure 1). We compared this to decoding for the first ordinal position in movies (as described in the manuscript). In Figure S1, ‘cross-decoding’ refers to the line for that first ordinal position only. We repeated this process for the early and late training windows.

The results indicate that decoding within static conditions is very similar to cross-decoding from a static image to a movie, when generalizing to the first ordinal position. When training on the early time window, the time courses are extremely similar. When training on a late time window, the only divergence is after 300 ms, at which point decoding was greater for the model tested within-static trials than the one cross-decoding movie trials. One possible explanation for this is that as the movie changes, the second orientation appears and thereby decreases predictions for the first ordinal position. However, this cannot fully explain why we do not see the pattern for the early training window after 300 ms. Irrespective, generalizing from static to movie trials at the very beginning of movies strongly resembles static-static decoding.

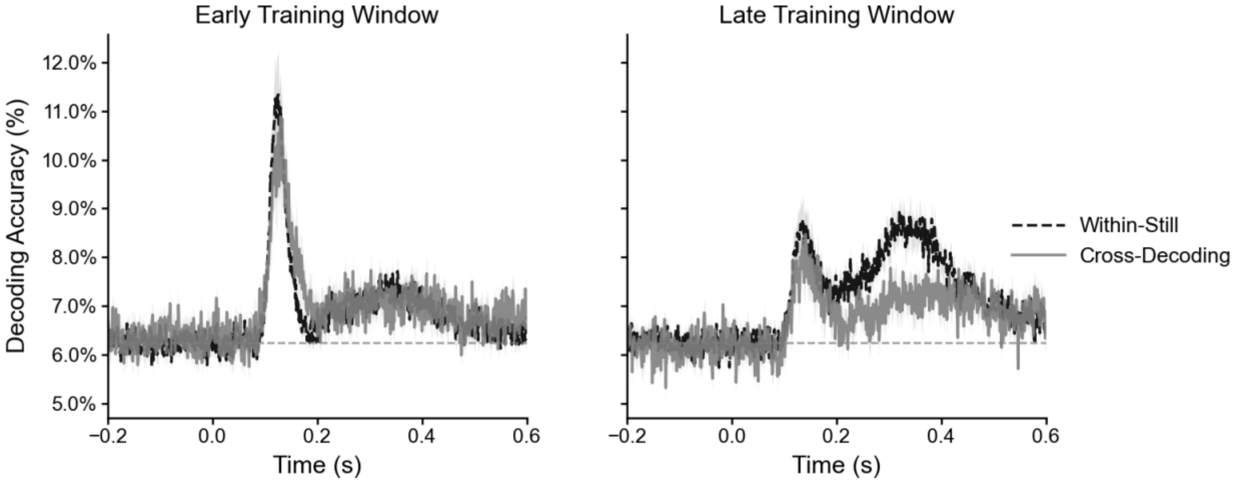


Supplementary Figure 1. Decoding for a model trained on an early and late averaged time windows within static trials and applied a) within static trials and b) to cross-decode the *first ordinal position* in dynamic trials.

#### Example of Movie Stimulus

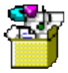

0022_right.mp4

Supplementary Movie 1. An example of one of the stimuli used for movie trials: a 3-second movie of a head rotating from one position to another.
